# The ALMaSS flower resource model (v1.0): daily nectar, sugar, pollen and pollen quality for habitats and crops, driven by weather and farm management

**DOI:** 10.64898/2026.12.21.774652

**Authors:** Xiaodong Duan

## Abstract

Pollinator models need floral resources that vary by day, year and field, and that respond to weather and farm management. I describe and evaluate the flower resource model of ALMaSS, an agent-based landscape and species model. Per-species models predict the start and end of flowering from daily weather; each end model is tested on the target climate so that flowering always ends, a property that accuracy scores cannot reveal. Habitat species compositions and per-flower amounts turn the flowering windows into daily nectar, sugar, pollen, pollen quality for three bee species and open flowers, precomputed for each landscape from its own weather. Crops flower by development stage during the simulation, and sowing, cutting, grazing and harvest change their flowers. Phenology models were cross-validated and compared with Danish flowering records, which were also used to correct the windows of 25 species, and habitat amounts were compared with published values where independent ones exist; crop timing, pollen quality and open flowers have not yet been evaluated. In 31 Danish landscapes the model gives on average 1.3 g sugar and 0.9 g pollen per m^2^ of land per year. Supply is low until about 20 April, peaks with winter rape in mid-May, dips briefly in early June and then stays at a lower level through summer. Season totals are fixed per species, so differences in amount reflect land use, which varies almost twofold between landscapes; weather shifts the date by which half the sugar is supplied by about two weeks between years. The code, the fitted phenology models and habitat tables for 653 Danish landscapes are released with this preprint, and the tables can be read by other pollinator models.

## 1 Introduction

Bees and other pollinators are limited by the pollen and nectar within their foraging range, and by when it is available. In farmland the supply is uneven in time: mass-flowering crops give short pulses, and the gaps between pulses can limit pollinators more than the annual total (Timberlake et al., 2019; Horn et al., 2021). A model that predicts pollinator populations, or how they respond to land use and pesticides, therefore needs floral resources that are resolved in space (by habitat and field), in time (by day) and between years, and that respond to the two things that change them in farmland: weather and management.

Floral resources enter pollinator models in several ways. The most common is a score or a static value per land-cover class, as in the Lonsdorf model and the InVEST crop pollination model (Lonsdorf et al., 2009; Groff et al., 2016). National maps have been built from vegetation plots and land cover at monthly resolution (Ausseil et al., 2018; McCarthy et al., 2025). Colony models such as BEEHAVE read daily lists of nectar and pollen per patch, made by separate tools from crop maps and flowering calendars (Becher et al., 2016; Horn et al., 2021). These approaches share three limits. Flowering dates are fixed or follow a single rule, so the same calendar is used in every year and region. Crops are treated like habitats, although their flowering depends on sowing date, cutting and harvest. And the species that make up a habitat, and how much each produces, are rarely traceable to data.

ALMaSS (Animal, Landscape and Man Simulation System; Topping et al., 2003; Topping and Duan, 2024) is an agent-based system with landscapes mapped at 1 m resolution, daily farm management by farm type and crop rotation, and vegetation that grows with the weather. It includes models of honeybees, *Osmia bicornis* and other pollinators (Ziółkowska et al., 2023; Capela et al., 2024; Duan et al., 2025). Pollen and nectar were first implemented in ALMaSS by C. J. Topping in 2021; a version for the B-GOOD project, used by Capela et al. (2024), linked nectar and pollen to accumulated degree-days, for crops counted from sowing and for other vegetation with species curves superimposed on the same rule. Pollen quality was not represented, and the amounts carried scaling factors without a documented source.

This preprint documents the model that replaces it, as it runs in ALMaSS today. It has three aims:

**A1** to describe the model completely enough to re-implement it (Sections 2–5);

**A2** to evaluate each part, against independent data where they exist, and to state which parts are not yet evaluated (Section 6);

**A3** to show what the model gives for Danish landscapes: how much nectar and pollen they supply, when and from which habitats and crops, and whether land use or weather drives the differences between them (Section 7).

One landscape, DK_ID300 in north Jutland, serves as a running example: its species models, its habitat table, two of its fields and its supply are followed through the paper.

## 2 Model overview

### 2.1 Structure and design rules

The model separates what depends on management from what does not (Fig. 1). Natural and semi-natural habitats, including grassland, verges, hedges, forest, gardens and set-aside, change with the weather but are managed in much the same way from year to year. Their daily resources are therefore computed before the simulation, once per landscape from its weather, and read from a table. Crops depend on the farmer’s decisions: which crop is grown, when it is sown, and when it is cut or harvested. Their flowers are therefore computed during the simulation from crop development. Cutting and grazing act on both.

**Figure 1:**
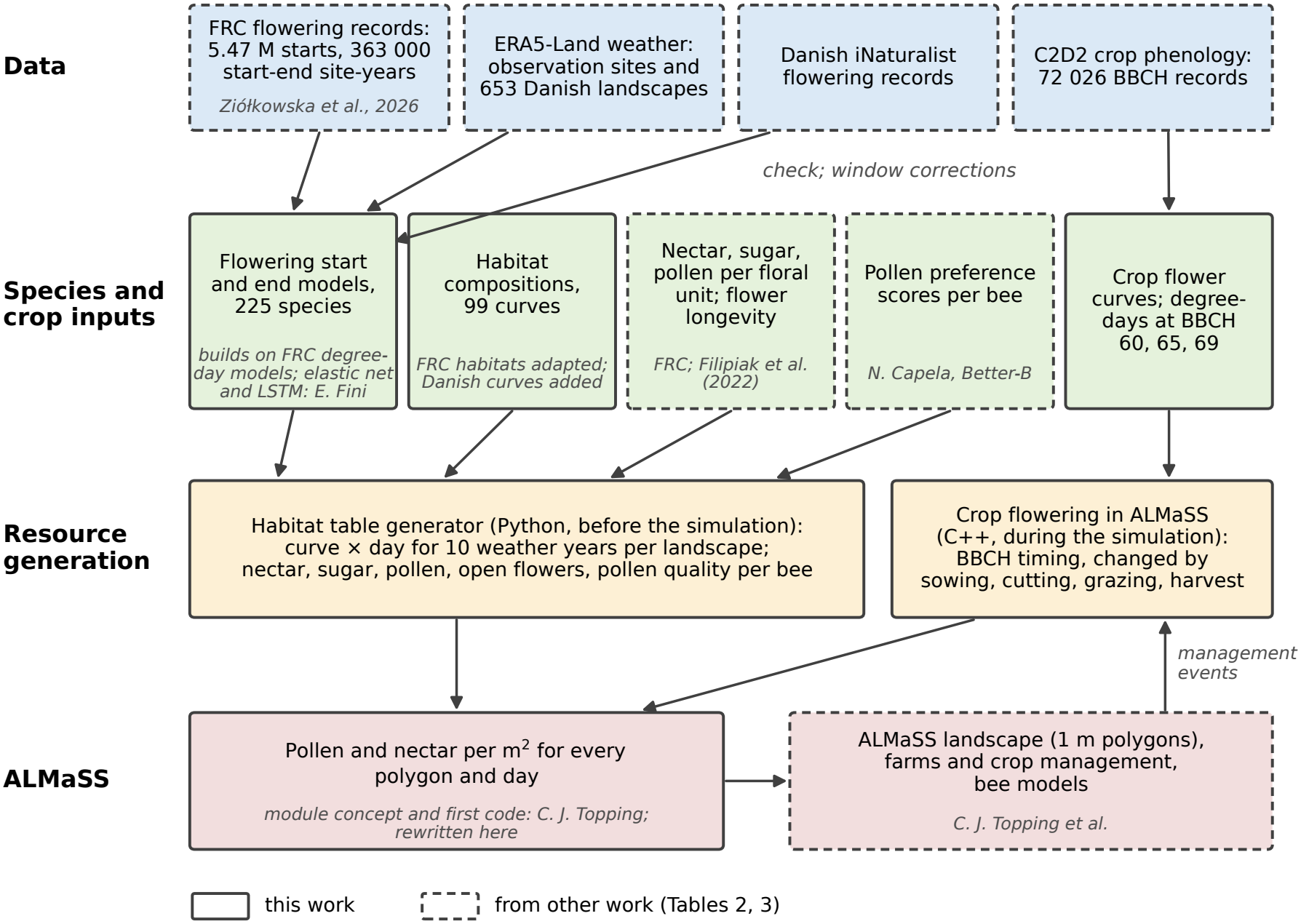
Data flow of the flower resource model, from the data (top) through the species and crop inputs and the resource generation to ALMaSS (bottom). Solid outline: made in this work; dashed outline: taken from other work (Tables 2 and 3), with the source in italics. Boxes made here that build on other work name it in italics. The Danish iNaturalist records are used to check the phenology models and to correct the windows of 25 species and the model choice of 6 (Sections 3, 4.3 and 6.3).

Three rules guided the design. First, *one species, one model*: every flowering species has its own phenology model and its own amounts; a habitat is the sum of its species, and a crop is a species with farm management. Second, *every borrowed value is recorded*: where a species has no model or no data, the value taken from another species is listed in the model files. Third, *the tables do not depend on ALMaSS* : a habitat table is a plain file with curve, day, nectar, sugar, pollen, pollen quality per bee species and open flowers, which any model that maps its patches to habitat curves can read.

Table 1 compares the model with the previous ALMaSS module, and Table 2 lists where each component comes from. Each component is described in the same order: what it represents, its data, its implementation, and where it is evaluated.

**Table 1:** The previous ALMaSS flower module and the current model.

| Item | Previous module (Capela et al., 2024) | Current model |
|---|---|---|
| Flowering timing, habitats | one degree-day rule, species curves superimposed | per-species start and end models fitted to observations (Section 3) |
| Flowering timing, crops | degree-days from sowing, fixed windows | degree-days at BBCH 60, 65 and 69, fitted to crop phenology data (Section 5.2) |
| Habitat composition | species lists and densities from the B-GOOD project | FRC habitats and densities adapted to Danish habitat types; source recorded per curve (Section 4.1) |
| Per-flower amounts | B-GOOD project data, scaled by undocumented factors | FRC production per floral unit, unscaled (Section 4.2) |
| Pollen quality | not represented | preference score 0–3 per bee: honeybee, *Osmia*, bumblebee |
| Open flowers | not represented | open floral units per m<sup>2</sup> from flower longevity |
| Cutting and grazing | flowers removed at cutting | removal, degree-day regrowth, grazing factor (Section 5.3) |
| Inputs per landscape | one table for all landscapes | one table per landscape, from its own weather |

**Table 2:** Provenance of the model components: where each comes from and what this work adds.

| Component | Origin | This work |
|---|---|---|
| Pollen and nectar in ALMaSS; conceptual model | first implementation and concept by C. J. Topping (2021); B-GOOD version by X. Duan (2023), used by Capela et al. (2024) | replaced by the current model; the previous behaviour is kept behind switches |
| Flowering observations; degree-day phenology models | Floral Resource Calculator (FRC), Better-B project, Jagiellonian University (Ziółkowska et al., 2026) | data for all fits; FRC degree-day models used as baseline and as fallback for data-poor species |
| Habitat compositions; per-flower production | FRC habitats and production values (Filipiak et al., 2022) | adapted to Danish habitat types; Danish monitoring, garden, park, woody and ley curves added |
| Elastic net and LSTM phenology models | first ALMaSS models by E. Fini (Fini, 2026) | refitted per species on the FRC observations, together with thermal, climate, bounded and thermal-floor models; termination check; model choice |
| Pollen preference scores | N. Capela, Better-B project (Capela, 2025b,a) | pollen-weighted daily quality per bee |
| Flower longevity | Filipiak et al. (2022) | open flowers per day |
| Crop flower curves, management rules, generator, ALMaSS coupling, evaluation, Danish application | this work | – |

**Table 3:** Data used by the model. Third-party data are not redistributed with the model; the repository documents where to obtain them and the scripts that turn them into model inputs.

| Data | Content, resolution and period | Used for |
|---|---|---|
| FRC flowering observations (Ziółkowska et al., 2026) | 5.47 million start-of-flowering (BBCH 60) records and 363,000 start–end site-years, compiled from PEP725, DWD, CNC, Jagiellonian University surveys and other sources; Europe | phenology fits (Section 3) |
| ERA5-Land (Muñoz-Sabater et al., 2021) | hourly, 0.1°, 1950–2025 | phenology fits; landscape weather |
| Danish iNaturalist records (iNaturalist, 2026) | research-grade records annotated as flowering, 74 species with ≥ 30 records | check of flowering windows; correction of 25 windows and 6 model choices |
| FRC production and habitat tables (Ziółkowska et al., 2026), FRC Tool v1.0.1 (Ziółkowska, 2026); Filipiak et al. (2022) | per-flower nectar, sugar and pollen; floral-unit density at full cover; habitat compositions; flower longevity | amounts, compositions, open flowers |
| NOVANA monitoring (Danish Environmental Protection Agency, 2026; Rasmussen et al., 2018) | Danish pin-point plots from 2014; stream-bank monitoring | Danish natural habitats, riverside strips |
| Garden and park counts (Baldock et al., 2019; Tew et al., 2021) | floral units and nectar sugar of 536 taxa in 80 British urban sites | gardens and parks |
| Grassland and amenity grass (Timberlake et al., 2019; Hicks et al., 2016) | floral surveys of farmland and urban grassland | pasture, amenity grass |
| Copernicus layers (European Environment Agency, 2020a,b) | dominant leaf type and imperviousness, 2018, 10–20 m | forest type; green share of built-up land |
| C2D2 crop phenology (Hughes et al., 2024, 2023; Boogaard et al., 2025) | 72,026 BBCH records of four crops, Europe | crop flowering thresholds |

### 2.2 Units and data

Per floral unit, quantities are in mg. Densities are floral units per m^2^ of habitat per season, and daily tables give mg per m^2^ of habitat per day. The floral unit follows the FRC: a single floret for clovers, a capitulum for Asteraceae and a flower otherwise. Sugar is the sugar content of the nectar; ALMaSS uses it as nectar quality. Landscape totals are given per m^2^ of land (water excluded). Table 3 lists the data the model uses.

## 3 Flowering phenology

### What it represents

For every species and year, the first and last day of flowering in a landscape, predicted from the landscape’s daily weather.

### 3.1 Data

All flowering observations come from the FRC data set compiled within the Better-B project (Ziółkowska et al., 2026). There were 5,469,102 records of the start of flowering (BBCH 60); after joining them to weather, 3,347,678 records in 181,352 cell-years were used. There were 362,998 site-years with both a start and an end (BBCH 69) record; after cleaning, 139,237 such pairs were used for the 126 species with at least five pairs. The data cover 247 species, keyed by FRC species ID. I grouped them by the number of start–end pairs: Tier 1 (at least 20 pairs, 73 species), Tier 2 (5–19 pairs, 53 species) and Tier 3 (fewer than 5 pairs, 121 species). Start models were fitted for every species with at least five start records (153 species). For 54 species the only start records come from a survey that visited sites on the first day of each month, so the recorded start is the visit date, about two weeks late on average; these species were flagged and keep the FRC default model.

Weather is hourly ERA5-Land (Muñoz-Sabater et al., 2021) for each 0.1*^◦^* cell holding an observation (7,754 cells), for the observation year and the year before. From it I derived daily mean, minimum and maximum temperature, light hours, humidity, snow depth, precipitation, hours within temperature and radiation bands, and vapour-pressure deficit.

### 3.2 Start of flowering

All models are fitted per species; observations are never pooled across species, because species differ in their responses and pooling lets data-rich species decide the result for data-poor ones. For each species, every candidate model is scored on the same ten folds of that species’ data. Four families were compared:

1. **Thermal time**, the FRC form: flowering starts when growing degree-days from 1 January reach a threshold. The threshold is the training-fold median, and the base temperature is chosen per species from a candidate sweep.
2. **Climate regression**: ridge regression on 29 calendar-anchored weather features (degree-days to fixed dates, winter chill, seasonal means and the previous autumn). Up to 20 features are selected inside each fold. A feature whose date falls on or after an observation’s start is masked, so that no model sees weather from after the event.
3. **Seasonal elastic net**: seven weather metrics over five seasons (up to 35 features), with penalties chosen by inner cross-validation. The feature set follows the first ALMaSS phenology models (Fini, 2026).
4. **LSTM**: a recurrent network on 21 daily weather series from 2 October of the previous year, with two layers of 64 units, trained in mini-batches, again following Fini (2026).

Species with fewer than five start records keep the FRC thermal-time model with default parameters, labelled unvalidated.

### 3.3 End of flowering

Every end model predicts the duration of flowering, and the end is the start plus the duration. Five families were compared: climate regression on the weather after the start; a seasonal elastic net; an LSTM on the 90 days after the start; a bounded regression of duration on the mean temperature of the 30 days after the start; and a thermal-time model with an ageing floor.

The ageing floor addresses a defect of pure thermal time. In the FRC end model, flowering progresses each day by

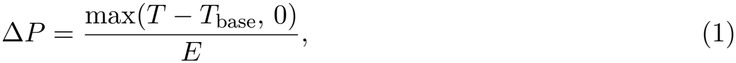

and ends when the progress *P* reaches 1. Here *T* is the daily mean temperature, *T*_base_ the base temperature and *E* the degree-days needed to complete flowering. On days colder than *T*_base_ nothing happens, so a plant that starts late in a cool autumn never stops flowering. I add a minimum rate:

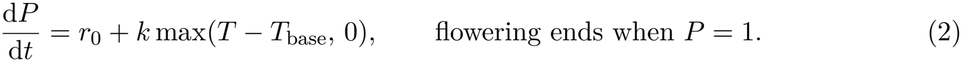

The term *r*_0_ (d*^−^*^1^) represents chronological ageing: flowers senesce even in the cold, so flowering cannot last longer than *D*_max_ = 1*/r*_0_ days; *k* (d*^−^*^1^ *^◦^*C*^−^*^1^) is the thermal rate. Eq. 2 contains pure thermal time (*r*_0_ = 0, *k* = 1*/E*) and a fixed duration (*k* = 0) as special cases. Per species, *D*_max_ is searched as a multiple of the median observed duration and *T*_base_ over a grid, and *k* follows from the observed durations. The 121 Tier 3 species have too few pairs to estimate *T*_base_ and *D*_max_; they use the FRC base temperature (10 *^◦^*C), *D*_max_ = 1.5*×* the median duration and *k* from their own pairs. This fallback is not validated.

### 3.4 Termination check and model choice

Accuracy scores cannot detect a model that never ends, because they are computed on observed pairs, and those always ended. Every candidate end model was therefore run from every observed start and on Danish weather (starts in 2016–2024, run on the weather of 2016–2025), and any method that failed to end in any site-year was excluded for that species.

Each species then takes the terminating method with the lowest out-of-sample RMSE. End models are scored from the *predicted* start, which is what a simulation uses. Feature selection was moved inside the folds after a permutation test showed that selecting on all rows inflated the scores of small species. The final models were refitted on all data per species. After the check against Danish observations (Section 6.3), the cross-validated choice was replaced where it was clearly wrong in Denmark and a better model existed: the start of *Ficaria verna* (climate regression) and *Veronica chamaedrys* (FRC thermal time), and the end of *V. chamaedrys*, *Hypericum perforatum*, *Origanum vulgare* and *Medicago sativa* (thermal floor) and of *Geum rivale* (bounded regression). Flowering ends by 31 December at the latest, except for *Lamium album*, whose end is its median observed duration (179 days), capped at day 291, its latest reliable record. Table 4 gives the final model set for the 225 species of the model registry; the model of each species is listed in the registry file of the repository. For Denmark, 200 of these models are used: 190 for their own species and 10 only for other species without a model of their own. The other 25 are fitted but their species do not occur in the Danish habitat compositions.

**Table 4:**
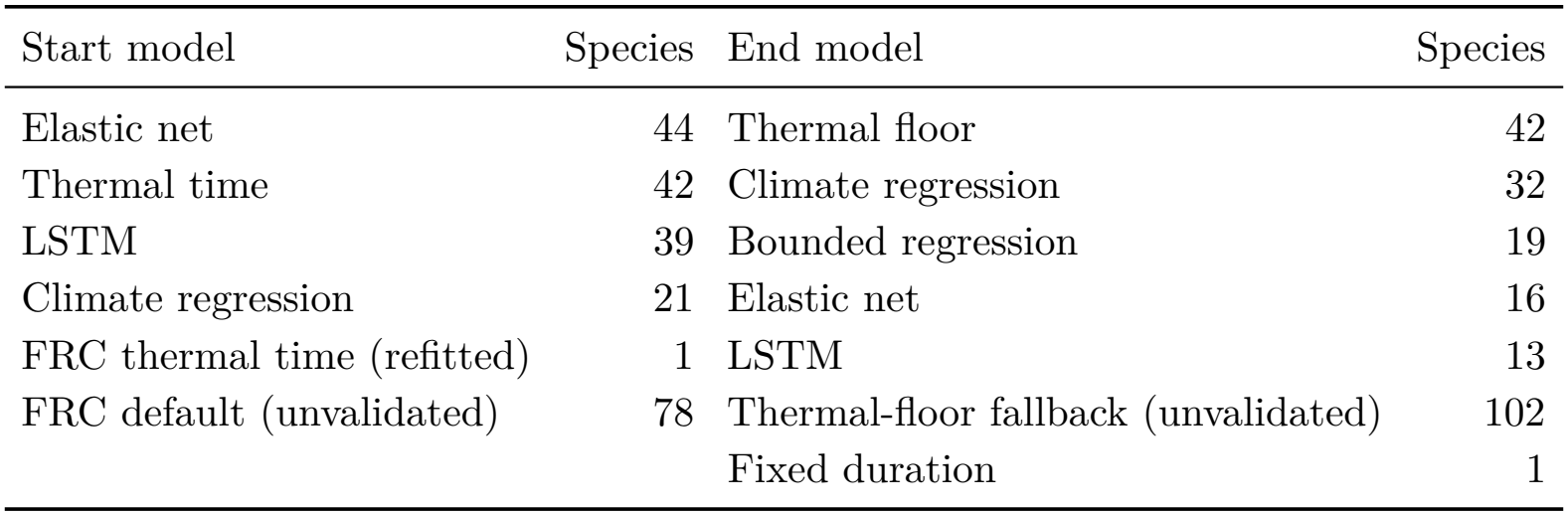
Final phenology models for the 225 species of the model registry.

#### Running example

On the weather of DK_ID300 (2016–2025), dandelion (*Taraxacum officinale*) is predicted to flower from day 109 to 146, and red clover from day 155 to 295.

## 4 From species to daily habitat tables

### What it represents

For every habitat curve and day of a landscape’s weather: nectar, sugar and pollen per m^2^ of habitat, the pollen quality for three bees, and the number of open floral units per m^2^.

### 4.1 Habitat compositions

Each ALMaSS habitat type is assigned a habitat *curve*: a list of flowering species with their floral-unit densities per m^2^ per season. The curves hold the *realised* flower production of the habitat as managed in Denmark, before bees take any. Wherever possible the composition comes from Danish data; where none exist, from the nearest north-west European data, adjusted to Danish conditions. The Danish composition file has 2,752 species rows in 99 curves. Table 5 summarises the curves in use.

**Table 5:** Danish habitat curves in use, ordered by share of Danish land (653 landscapes, water excluded): main habitat types, share of land, source of the composition, the three species that supply the most sugar, and season sugar and pollen per m^2^ of habitat (mean annual sum on DK_ID300 weather, 2016–2025). Curves 84–93 are shown as one row (area-weighted mean, range in brackets). The rows cover 41.7 % of Danish land; fields (crop curves) are not included.

| Curve | Main habitat types | Land (%) | Source | Main sugar species | Sugar | Pollen |
|---|---|---|---|---|---|---|
| 73 | permanent pasture | 8.05 | Timberlake et al. (2019) | *Taraxacum*, *Cirsium arvense*, *Trifolium repens* | 0.35 | 0.25 |
| 3 | forest (deciduous) | 6.53 | FRC G1, Danish tree shares | *Tilia cordata*, *Crataegus*, *Acer pseudoplatanus* | 1.79 | 2.14 |
| 84–93 | built-up with parkland | 4.83 | park curve 35 × green share | *T. repens*, *Taraxacum*, *Bellis* | 0.37 (0.21–0.50) | 0.23 (0.13–0.31) |
| 4 | forest (coniferous) | 4.82 | FRC G3 | *Vaccinium myrtillus*, *Calluna*, *Crataegus* | 0.76 | 0.53 |
| 34 | garden | 3.71 | Baldock et al. (2019); Tew et al. (2021) | *Fuchsia*, *Hebe*, *Skimmia* | 2.75 | 2.08 |
| 78 | marsh | 2.51 | NOVANA, bog and fen | *Cirsium palustre*, *Angelica*, *Calluna* | 1.88 | 0.85 |
| 5 | forest (mixed) | 1.86 | FRC G4, Danish tree shares | *Tilia*, *Crataegus*, *Vaccinium* | 1.18 | 1.20 |
| 77 | heath | 1.59 | NOVANA, heath | *Calluna*, *Erica tetralix*, *Salix* | 2.63 | 0.84 |
| 82 | low-yield pasture | 1.49 | NOVANA mix and curve 73 | *Calluna*, *Cirsium palustre*, *Angelica* | 1.10 | 0.51 |
| 17 | roadside verge | 0.97 | FRC verges | *T. repens*, *Centaurea jacea*, *Taraxacum* | 0.42 | 0.60 |
| 29 | riverside | 0.83 | NOVANA stream banks | *Angelica*, *Cirsium oleraceum*, *C. palustre* | 4.57 | 1.91 |
| 32 | hedge, hedge bank | 0.79 | Danish hedge shrubs + verge | *Crataegus*, *Prunus avium*, *T. repens* | 1.75 | 1.32 |
| 80 | wet natural grass | 0.71 | NOVANA, wet meadow | *C. palustre*, *Angelica*, *Mentha aquatica* | 1.77 | 0.84 |
| 83 | amenity grass | 0.64 | Hicks et al. (2016) | *T. repens*, *Taraxacum*, *C. arvense* | 0.07 | 0.04 |
| 79 | dry natural grass | 0.57 | NOVANA, dry grassland | *Centaurea scabiosa*, *Crataegus*, *Origanum* | 1.61 | 0.96 |
| 81 | salt marsh | 0.38 | NOVANA, salt meadow | *T. repens*, *C. arvense*, *Mentha aquatica* | 0.17 | 0.08 |
| 94 | young forest | 0.34 | shrubs + 0.5 × fallow | *C. arvense*, *Sonchus arvensis*, *Tilia* | 0.56 | 0.32 |
| 95 | copse | 0.32 | Danish woodland-edge shrubs + verge | *Tilia*, *Crataegus*, *Salix caprea* | 3.30 | 2.20 |
| 74 | energy crop | 0.19 | *Salix caprea* proxy | *Salix caprea* | 0.68 | 1.38 |
| 27 | field boundary | 0.19 | FRC field margins | *Daucus carota*, *Linaria vulgaris*, *C. arvense* | 2.23 | 3.21 |
| 24 | permanent set-aside | 0.10 | FRC fallow 11–15 years | *C. arvense*, *Solidago gigantea*, *S. canadensis* | 0.55 | 0.74 |
| 41 | orchard | 0.08 | FRC, *Malus* | *Malus domestica* | 1.38 | 0.71 |
| 23 | wasteland | 0.07 | Danish mix + *Lamium album* | *C. arvense*, *Rubus fruticosus*, *T. repens* | 1.67 | 1.29 |
| 96 | woodland margin | 0.04 | Danish woodland-edge shrubs + verge | *Tilia*, *Crataegus*, *Salix caprea* | 2.22 | 1.60 |
| 44 | bush fruit | 0.04 | Danish crop areas | *Ribes nigrum*, *Fragaria* × *ananassa* | 0.48 | 0.07 |
| 98 | single tree | 0.03 | deciduous tree layer | *Tilia*, *Acer pseudoplatanus*, *Sorbus aucuparia* | 1.68 | 2.00 |
| 97 | scrub | 0.02 | Danish woodland-edge shrubs + verge | *Tilia*, *Crataegus*, *Salix caprea* | 2.94 | 2.00 |

#### Forest (curves 3–5)

Forest polygons take a deciduous, coniferous or mixed curve by the Copernicus dominant leaf type layer of 2018 (European Environment Agency, 2020a): the broadleaf share of the tree pixels in the polygon, *≥* 70 % deciduous and *≤* 47.5 % coniferous. These thresholds reproduce the Danish forest statistics (44 % broadleaved, 35 % coniferous and 12 % mixed stands, i.e. 48, 38 and 13 % of stocked forest; model 49, 36 and 14 % over 5,537 km^2^ of forest; Nord-Larsen et al., 2024). The compositions are the Continental EUNIS forest habitats of the FRC (broadleaved G1, coniferous G3, mixed G4) without the non-native *Robinia* and *Castanea*, with the cover of the broadleaved trees scaled to the Danish tree-species shares (Nord-Larsen et al., 2024) and lime as *Tilia cordata*. Only climbing ivy flowers (De Schuyter et al., 2024), so ivy cover counts at 0.25 in broadleaved and mixed forest and not at all under conifers. Deciduous forest gives 1.79 g m*^−^*^2^ yr*^−^*^1^ (lime 60 % of it), mixed 1.18 and coniferous 0.76.

#### Woody habitats (curves 32, 94–98)

Hedges, copses, woodland margins and scrub combine a woody belt and a herb layer. The woody species and their weights come from the Danish part of the EFSA flowering survey (Foulum and Hinnerup, March–August; weight = share of polygons with the species *×* mean abundance class) for hedges (8 polygons) and copses and forest edges (18 polygons). The woody belt counts as fully flowering canopy, and the herb layer is the roadside-verge curve 17, the nutrient-rich herb flora of hedge bottoms (Aude et al., 2003). Woody/herb shares are 50/50 for hedges and hedge banks, 80/20 for copses, 50/50 for woodland margins and 70/30 for scrub. Single trees take the deciduous tree layer of the forest curve. Young afforestation on farmland (curve 94) has planted trees too young to flower (Danusevičius and Brazaitis, 2011); it holds 4 % woodland-edge shrubs and half the Danish fallow curve as field layer.

#### Danish monitoring plots (curves 77–82)

Heath, bog and fen, dry grassland, wet meadow and salt meadow come from the national monitoring programme NOVANA (Danish Environmental Protection Agency, 2026). I used the pin-point plots (16 pins in 0.5 *×* 0.5 m) recorded from 2014 on and grouped them by the habitat type recorded for each plot: salt meadow (habitat types 1310, 1330, 1340), heath (2140, 2310, 2320, 4010, 4030, 5130), bog and fen (2190, 7110–7230), wet meadow (6410, fresh meadow) and dry grassland (2330, 6120, 6210, 6230). Grouping by the protected-habitat polygon a plot falls in would mix in plots of other types: in salt-meadow polygons only 44 % of the plots are salt meadow. A species’ density is its mean cover *×* the FRC density at full cover. Extensive (low-yield) pasture (curve 82) mixes these curves and the pasture curve 73 in the proportions in which low-yield grassland overlaps the protected-habitat types nationally.

#### Riverside (curve 29)

The unmown 1–5 m strips along Danish streams are monitored as habitat type 6430 at about 800 stream stations (Rasmussen et al., 2018). The monitoring records which species grow there, not their cover. Each species’ cover is its share of all records *×* the mean number of species per strip (21) *×* its mean cover where present in the NOVANA plots, scaled so that the summed cover equals that of wet-meadow plots.

#### Gardens and parks (curves 34, 35)

The floral units counted in 40 garden and 40 park sites in four British cities (Baldock et al., 2019) are combined with the nectar sugar per floral unit and day of all 536 taxa (Tew et al., 2021), which reproduces the published site values (median 8,988 *µ*g m*^−^*^2^ d*^−^*^1^ in gardens, 2,235 in parks). Garden taxa without FRC data (313, mostly ornamentals) keep their own names: their sugar is Tew et al.’s value, their timing that of a modelled species with the same flowering months in the counts (a congener where possible), and their pollen a genus or median FRC pollen:sugar ratio. Built-up land with parkland takes the park curve scaled by the landscape’s green share, the unsealed share of built-up land in the Copernicus imperviousness layer of 2018 (European Environment Agency, 2020b), in steps of 0.1 (curves 84–93).

#### Grassland and set-aside

Permanent pasture (curve 73) comes from the survey data of Timberlake et al. (2019): 14 species make up 99 % of the nectar sugar, led by *Taraxacum officinale*, *Cirsium arvense* and *Trifolium repens*. Each species’ sugar per m^2^ is converted to an FRC density, so that FRC per-flower amounts and quality are used unchanged. Background and amenity grass (curves 76, 83) use the same species at 0.50 and 0.07 g m*^−^*^2^ yr*^−^*^1^ (Hicks et al., 2016). Rotational fallow (curve 75) uses measured Polish fallow densities of six species. Permanent set-aside (curve 24) uses the FRC composition of 11–15-year-old Polish fallows; goldenrods are recorded five times less often in Denmark relative to the tall herbs they grow with (GBIF.org, 2026), so their cover is 1.6 % instead of 8 %.

#### Other curves

Orchards (curve 41) hold *Malus domestica* at FRC density and full cover. Energy willow (curve 74) uses *Salix caprea* as a proxy for *S. viminalis*, at FRC density *×* the mean flowering over a three-year coppice cycle (Reddersen, 2001) *×* the willow share of energy-crop area. Bush fruit (curve 44) holds strawberry and blackcurrant in proportion to their Danish areas. Roadside verges and field margins (curves 17, 27) are the FRC verge and margin data. Wasteland (curve 23) is a Danish mix from the previous ALMaSS module, with *Lamium album* added at 10 % of the sugar.

In the curves built from cover, the cover of a monocarpic biennial includes rosettes that do not flower that year, while the FRC densities were measured inside flowering populations (Baude et al., 2016). Field data put the share of established rosettes that flower in a given year at about a fifth to a half (de Jong and Klinkhamer, 1988; Falińska, 1997; Ballegaard and Warncke, 1985), so the three monocarpic biennials in these curves (*Cirsium palustre*, *Daucus carota*, *Pastinaca sativa*) flower with one third of their cover. Species are matched to the FRC by name, with spelling variants and synonyms resolved. Species without FRC values (48 names in the Danish curves, mainly wind-pollinated trees, grasses, sedges and ferns) produce nothing.

### 4.2 Per-flower amounts and pollen quality

Pollen, nectar and sugar per floral unit come from the FRC production table (Filipiak et al., 2022), with three changes. Pollen of wind-pollinated taxa (grasses, sedges, rushes, plantains, birch, oak, beech and the other wind-pollinated trees) is set to zero, because bees rarely collect it; *Salix*, *Alnus* and *Corylus* keep theirs, being early-spring forage. Missing pollen amounts are filled from the UK pollen data set (Baude et al., 2025) as volume per flower *×* 1.31 mg *µ*l*^−^*^1^, the median ratio of FRC mass to UK volume over 80 species. Dandelion pollen per head is 3.7 mg instead of 20.9 mg, from 2.8 *µ*l per head (Hicks et al., 2016). In total the production table has 665 taxa.

Pollen quality is a preference score per bee, made by N. Capela in the Better-B project (Capela, 2025b), for *Apis mellifera*, *Osmia bicornis* and *Bombus terrestris* and 408 plant species. It is the sum of three 0/1 criteria: the bee has been recorded visiting the plant; the pollen’s protein:lipid ratio is in the bee’s preferred range; and its K:Na ratio is below the mean of the plants the bee visits. A plant the bee is not known to visit scores 0 and is not assessed further, so the scale reads 0 no interaction, 1 poorly, 2 moderately and 3 strongly preferred; where species-level nutrient data are missing, genus or family values are used (Capela, 2025b). The model uses an updated version of the published table (Capela, 2025a), provided by N. Capela in March 2026, which differs for 31 of the 408 species; the production table holds the final scores of the 265 taxa that match the FRC species. Taxa without a score are left out of the quality mean.

### 4.3 Daily tables

For each species and year, the phenology models (Section 3) predict the flowering window from the landscape’s weather. Within the window, the species’ season total (density *×* amount per floral unit) is spread as a symmetric beta curve:

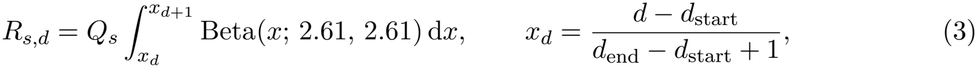

where *R_s,d_* is the amount of species *s* on day *d*, *Q_s_* its season total per m^2^ of habitat, and *d*_start_ and *d*_end_ the first and last day of the window. The shape parameters put 15 % of the total in the first 27.5 % of the window, 70 % in the middle 45 % and 15 % in the last 27.5 %, the phase shares of Jachuła et al. (2021) used by the FRC, but without the steps between phases. Because each day’s share is the integral over that day, the season total is the same every year and weather moves only its timing and length. Field studies show symmetric, skewed and multi-peaked flowering curves, and no single shape fits all species (Clark and Thompson, 2011; Stemkovski et al., 2023).

The generator sums the species of each curve for each day. The pollen quality of curve *c* for bee *b* on day *d* is the pollen-weighted mean score of the scored species flowering that day:

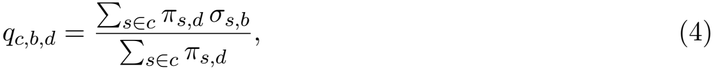

where *π_s,d_* is the pollen of species *s* on day *d* and *σ_s,b_ ∈ {*0, 1, 2, 3*}* its score for bee *b*. Species without a phenology model take a congener’s model where one exists (for example strawberry from *Fragaria vesca*); the named garden taxa take the model of a species with the same flowering months. Species with neither contribute nothing.

#### Open flowers

For every species with nectar or pollen, the floral units that open on day *d* (density *×* the day’s share from Eq. 3) stay open for the species’ flower longevity *L_s_* and are counted on each of those days, up to the end of the window:

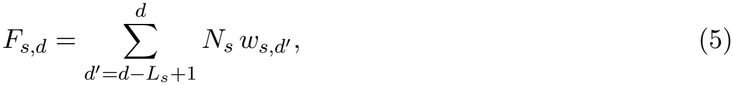

where *N_s_* is the season density and *w_s,d′_* the day’s share. *L_s_* is the species median of the flower longevities in the database behind the FRC production values (807 records of 445 species; Filipiak et al., 2022), else the median of the genus or the family, else the overall median (3.0 days). Weighted by floral units, 75 % of the Danish habitat flowers have a species value, 4 % a genus, 7 % a family and 14 % the overall median.

#### Danish window corrections

Three corrections, calibrated on Danish observations, are applied to the modelled windows. Where a species’ modelled end differs from the 95th percentile of its Danish iNaturalist records by more than 30 days (25 species, among them red and white clover, meadowsweet and herb Robert), its window takes the modelled start and the Danish duration (95th *−* 5th percentile); two species with an unvalidated default start (daisy, borage) start at the 5th percentile. Bramble ends 19 days later and ivy flowers for 70 days, from the citizen-science records of beeplants.eu (2024–2026). Flowering currant and gooseberry, which use the blackcurrant model, start 16 and 6 days earlier and flower for 25 and 14 days (Masierowska, 2020). Spring-flowering trees and shrubs flower for at least 14 days in a year (alder 17 days; Dąbrowska and Kaszewski, 2012), the span recorded in single Danish gardens; a population in a 10 *×* 10 km landscape flowers longer than a single plant (Nagahama and Yahara, 2019), so this is a lower bound.

#### Output and weather

The output is one table per landscape: curve *×* day for ten weather years (99 curves *×* 3,650 days), with nectar, sugar, pollen, three pollen-quality columns and open flowers. Day indices follow the ALMaSS weather file, so longer simulations wrap around in the same way as the weather. Generating one table takes about 10 s. Each of the 653 Danish landscapes (10 *×* 10 km windows covering the country, built from national data for 2024, landscape version 2026.02; Duan et al., in prep.) has its own weather file from ERA5-Land for 2016–2025, with 15 variables per hour in true solar time, taken at the land point nearest the landscape centre. Where that cell has no land data (fjords, belts), the nearest land point within 15–60 km was used (213 landscapes); for 9 landscapes on small islands or nearly empty sea windows, atmospheric variables come from ERA5 at 0.25*^◦^*.

## 5 Crops and management in ALMaSS

### What it represents

The flowers of each field, given its crop, sowing date, development and management, and the effect of cutting, grazing and harvest on fields and habitats.

### 5.1 Which crops flower and how much

Of the 136 Danish crop types in ALMaSS, crop curves timed by BBCH stage are used for winter rape, potato, peas, field (faba) bean, whole-crop legumes and white clover grown for seed, and a degree-day window for maize. Clover-grass leys use habitat curves 42 (conventional) and 99 (organic). Rotational set-aside uses the Danish fallow curve 75; sown flower and pollinator set-aside (43,400 ha in 2024) are their own crops on a flower-strip curve, with no flowers before sowing. They are sown in April and stand for two years. Cereals, grass seed and beets have no flowers, because they are wind-pollinated or harvested before flowering. The crop-to-curve mapping is a file of the repository.

Each crop curve has per-flower nectar, sugar and pollen and a season total of flowers per m^2^ (Table 6). Winter rape flowers 9,630 times per m^2^ per season, close to the 10,300 (6,500–14,000) counted in Polish winter-rape fields (Kołtowski, 2007), and each flower gives 1.05 mg sugar, their field mean; British spring rape secretes about 1.1 mg per flower and day, and flowers last one to two days (Harris et al., 2024). The faba bean values agree with measured standing sugar and pollen grain counts (Bailes et al., 2018; Brandes and Beyer, 2025). No flower counts or nectar measurements exist for field pea; its flowers per m^2^ follow from Danish yields and typical yield components, and its per-flower amounts are those of the FRC congener *Lathyrus pratensis*. Crop pollen quality comes from the same preference scores; rape, maize and pea are not scored and keep a placeholder of 1, the lowest score of a visited plant. Open crop flowers follow from each day’s opening share and the flower longevity of the crop species (Filipiak et al., 2022): winter rape 1.5 days, potato 4.5, maize 3.0, peas and whole-crop legumes 3.1, faba bean 1.2 and white clover 2.0.

**Table 6:** Crop flower amounts (per flower: nectar sugar and pollen, mg).

| Crop | Flowers m<sup>−2</sup> | Per-flower amounts | Basis |
|---|---|---|---|
| Winter rape | 9,630 | 1.05 mg sugar, 0.98 mg pollen | Polish fields 10,300 (6,500–14,000) flowers m<sup>−2</sup> (Kołtowski, 2007); 930 flowers per plant (Carruthers et al., 2017) |
| Potato | 95 | FRC *Solanum tuberosum*: 0.07 mg pollen, no nectar |  |
| Field (faba) bean | 3,000 | FRC *Vicia faba*: 0.86 mg sugar, 0.54 mg pollen | ∼75 flowers per plant (Bishop et al., 2016; Osborne et al., 1997) × 40 plants m<sup>−2</sup> (Brandes and Beyer, 2025) |
| Peas, whole-crop legumes | 470 | FRC *Lathyrus pratensis*: 0.31 mg sugar, 0.26 mg pollen | Danish field-pea yields 2015–2024 (Statistics Denmark, 2025) and typical yield components |
| White clover seed | 50,000 | FRC *Trifolium repens* per floret: 0.12 mg sugar, 0.03 mg pollen | 800–1,000 heads m<sup>−2</sup> with 60–70 florets (Boelt, 2015) |
| Maize | 42.5 | pollen only, 0.024 mg | previous module, no documented source; probably far too low |

#### Clover-grass leys

Leys are the second-largest sugar source (Section 7), so their density follows Danish data. In unfertilised clover–lucerne swards cut four times a year at three Danish sites, Cong et al. (2020) counted on average about 37 white-clover and 1.5 red-clover heads per m^2^ from late April to mid-October, at about 25 % white and 44 % red clover in the dry matter, i.e. 1.5 white heads per % of white clover; the same ratio is assumed in grass leys. In five-cut leys at two Danish sites (Fontaine et al., 2022), white/red clover made up 28/15 % of the dry matter at 120 kg N ha*^−^*^1^ and 16/13 % at 240 kg N ha*^−^*^1^. With these shares, the head counts of Cong et al. and the sugar per head and day of Tew et al. (2021), conventional leys (curve 42) supply 4.2 g sugar and 1.0 g pollen per m^2^ per year, and organic leys (curve 99) 7.5 and 1.8 g. The heads are entered as FRC florets, so that FRC pollen per floret and phenology are used.

### 5.2 Timing

In ALMaSS, crop development is driven by degree-days: each day adds the mean temperature above 0 *^◦^*C, counted from sowing or from the start of the growth phase. Flowering starts at BBCH 60, peaks at BBCH 65 and ends at BBCH 69, at degree-day thresholds per crop (Table 7). The season total is spread over the BBCH 60–69 interval with the same 15/70/15 shares, in proportion to daily degree-days, so warm days carry more flowers. The thresholds were fitted to the C2D2 crop phenology data (Hughes et al., 2024, 2023; Boogaard et al., 2025): 72,026 BBCH 30–89 records for winter rape, potato, peas and whole-crop legumes in 2,649 ERA5-Land cells across Europe. For each record, ALMaSS degree-days were accumulated from planting (from 1 March for winter rape) to the observation date. Per crop, trial medians per BBCH stage were made monotonic by weighted isotonic regression and read at BBCH 60, 65 and 69. C2D2 has no faba bean, so its BBCH 60 threshold comes from published first-flower dates (Villacampa et al., 2009; Ghaouti et al., 2008), with about four weeks of flowering (Brandes and Beyer, 2025). Maize keeps the degree-day window of the previous module.

**Table 7:** Degree-day thresholds of crop flowering.

| Crop | Counted from | BBCH 60 | BBCH 65 | BBCH 69 |
|---|---|---|---|---|
| Winter rape | 1 March | 335 | 486 | 663 |
| Potato | planting | 1,018 | 1,165 | 1,350 |
| Peas | sowing | 767 | 939 | 1,020 |
| Whole-crop legumes | sowing | 811 | 946 | 1,020 |
| Field (faba) bean | sowing | 750 | 980 | 1,210 |

### 5.3 Cutting, grazing and harvest

Management acts on crops and habitats alike. Cutting (silage, hay, orchard floor, set-aside topping) removes all flowers. Flowers stay at zero until the field has accumulated a set number of degree-days, then return over 200 degree-days to the uncut value. The delay is 500 degree-days, because meadow forbs and red clover re-flowered about five weeks after a June cut (Johansen et al., 2019; Wehn et al., 2019). Clover-grass leys (curves 42, 99) are not reduced by cuts, because their head counts were made under cutting: white clover keeps flowering, or flowers more, in leys cut four times a year (Cong et al., 2020). Grazing multiplies flowers by 0.8 while animals are on the field, from 19 % fewer floral units under conventional than under reduced grazing (Thompson et al., 2026); it applies to leys too. Harvest clears a crop’s flowers. Permanent pasture (curve 73) is exempt from both, because its survey values already include management. Set-aside is cut once between 1 April and 25 October and never between 1 May and 31 July, the Danish rule for 2024; flower set-aside is not cut.

### 5.4 Coupling to ALMaSS

At start-up, ALMaSS reads the landscape’s habitat table, the crop curves and a mapping from crop type to curve. Every curve named in the mapping or the polygon file must exist; a missing curve is reported, because it would otherwise give zero flowers without warning. Each day, habitat polygons take their curve’s value for the day from the table, multiplied by the cutting and grazing factor; built-up land with parkland, amenity grass and urban green land, which ALMaSS does not treat as vegetation, take their curve’s value directly. Fields take the curve of their current crop, computed from crop development for crop curves or read from the table for habitat-mapped crops such as leys. Pollen and nectar per m^2^ are written to per-cell maps that the bee agents read; when a polygon is cut, harvested or ploughed, its cells are cleared at once, so that bees do not find the removed flowers for the rest of the day. The settings are listed in Appendix A.

#### Running example

Fig. 2 follows DK_ID300 from species to field: two clover species, the clover-grass curve they belong to, a set-aside field cut for hay and a grazed ley.

**Figure 2:**
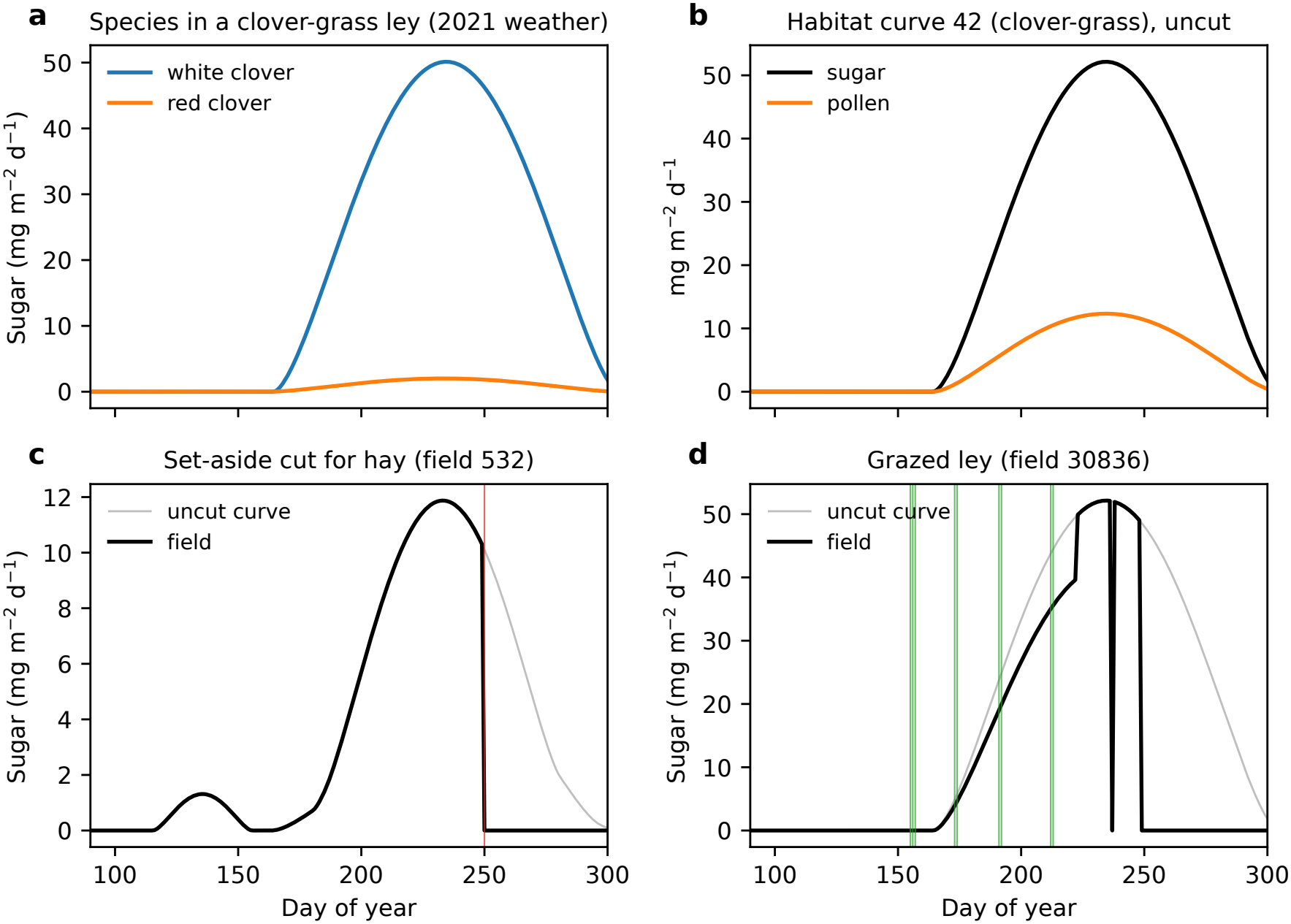
From species to field on DK_ID300 (weather of 2021). (a) Daily sugar of white and red clover per m^2^ of clover-grass ley. (b) Sugar and pollen of the clover-grass curve (curve 42). (c) A set-aside field (Danish fallow, curve 75) cut for hay: flowers are removed at the cut (red line) and return after the regrowth delay; grey, the uncut curve. (d) A grazed conventional ley in its last year: flowers at 0.8 *×* the curve on days with cattle on the field (green lines); its silage cut does not remove flowers, because the ley curve was counted under cutting, the harvest clears them for that day, and ploughing for the following winter crop ends them. Fields from a run of DK_ID300 without animals.

## 6 Verification and evaluation

Verification asks whether the code does what Sections 3–5 describe; evaluation asks whether the model matches the real system.

### 6.1 Verification

Two-year simulations of DK_ID300 with a fixed seed showed that, with all new options switched off and the previous inputs, the output is byte-identical to the previous code, and that farm management is unchanged by any flower setting. Crop flowering dates match the degree-day calculation: on DK_ID300 weather, winter rape flowers from 1 to 28 May (4 to 23 June in the previous module), potato from 29 June to 21 July, peas from 9 to 24 June and faba bean from about 1 June to 8 July. Permanent pasture reproduces its table values exactly, because it is exempt from management. All 653 landscape tables passed automated checks: format, no missing or negative values, sugar never above nectar, quality only with pollen, and every curve used in a landscape present in its table. Rebuilding the input files from their sources with the repository scripts reproduces them byte for byte, and the generator reproduces the DK_ID300 table of landscape version 2026.02.

### 6.2 Phenology accuracy

#### Start

Over 153 species (ten-fold, out-of-sample), the best method per species gave a median mean absolute error (MAE) of 6.4 days, against 6.5 days for the FRC degree-day models. It was better than the FRC for 93 of 150 species and better than the species’ mean day for 149 of 153. No family won everywhere: the LSTM did best for species with many records and the elastic net for mid-sized ones, while thermal time often had a small MAE but a negative *R*^2^, because it tracks the mean day but not the variation between years. Performance levelled off at about 1,000 records per species (Fig. 3a).

**Figure 3:**
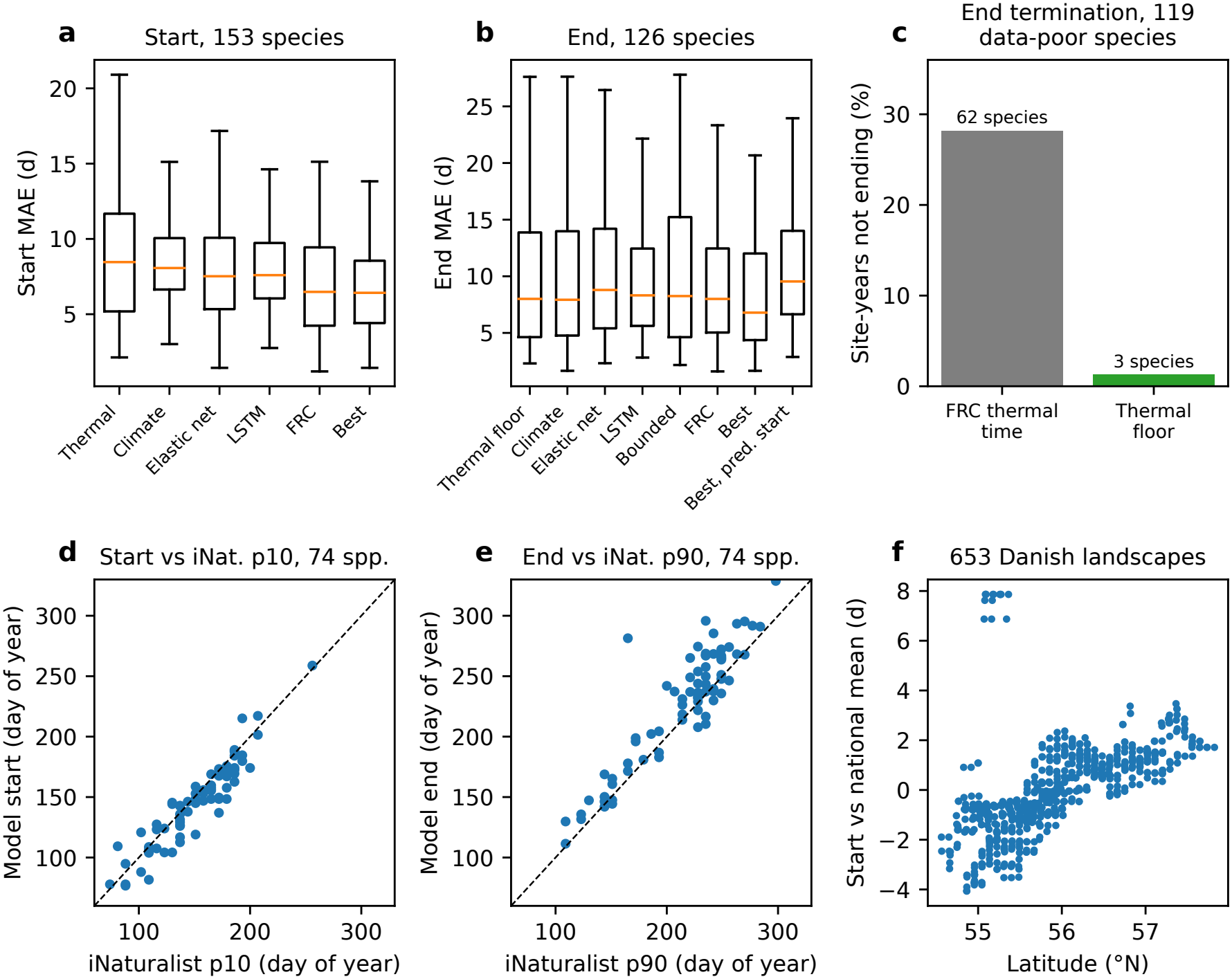
Phenology accuracy. (a) Start MAE per species by method (153 species, out-of-sample; boxes show median and quartiles, whiskers 1.5 *×* the interquartile range, outliers not shown). (b) End MAE by method from the observed start, and for the best model from the predicted start (126 species). (c) Mean share of years in which flowering does not end by 31 December for 119 data-poor species, FRC thermal time against the thermal floor (DK_ID300 weather, starts 2016–2024); labels give the number of species affected in at least one year. (d, e) Modelled mean start and end on DK_ID300 (2016–2025, with the Danish window corrections) against the 10th and 90th percentiles of Danish iNaturalist flowering records (74 species with *≥* 30 records); dashed line 1:1. (f) Mean modelled start of each of the 653 landscapes relative to the national mean, against latitude.

#### End

End dates are harder to predict: every family had a median *R*^2^ below zero across the 126 species. The best method per species gave a median MAE of 6.8 days from the observed start (FRC: 8.0 days; better for 102 of 126). From the predicted start, as in a simulation, the error rises to about 10 days (Fig. 3b).

#### Termination

Every selected end model terminated. The FRC thermal-time end model, started from every observed start, failed to end in 13.1 % of Tier 3 site-years (28 of 214). On Danish weather, started each year on its own predicted start as in ALMaSS, it ended after 31 December or never for 62 of 119 data-poor species, in 28 % of years on average. With the thermal-floor fallback this fell to 3 species and 1.3 % of years (Fig. 3c). The same mechanism makes pure thermal time too sensitive to temperature: across 66 Tier 1 species with at least 30 records, observed duration fell by a median 1.76 days per *^◦^*C of post-start warming, whereas thermal time gave 2.97 days per ^◦^C, steeper in 65 of the 66 species (median 1.5 times the observed slope per species). The thermal floor removes non-termination by construction and limits this over-sensitivity.

### 6.3 Timing in Denmark

Predicted windows on Danish weather (DK_ID300, 2016–2025) were compared with Danish iNaturalist records annotated as flowering (74 species with at least 30 records; iNaturalist, 2026). Within a species, the 10th and 90th percentiles of the observation dates match BBCH 60 and 69 closely (median differences *−*1 and +7 days against FRC records), so they serve as Danish references for the main flowering period. Before the Danish corrections, the modelled windows matched the 5th and 95th percentiles on average (start *−*4 days, end *−*3 days, medians), but the end was more than 30 days off in 25 species; red clover, for example, ended on day 192 against Danish records to day 291. With the corrections, the model start minus the 10th percentile is *−*5.8 days (median; IQR *−*12.9 to +1.5), and the model end minus the 90th percentile +12.5 days (IQR +2.0 to +23.8), as expected for an end placed at the last flowering records (Fig. 3d, e). These corrected windows are therefore not an independent test for the 25 corrected species. In the running example, dandelion, which is not corrected, flowers from day 109 to 146 against observed days 109 to 144; red clover, which is, flowers from day 155 to 295 against 158 to 270. Before correction, 25 of the 74 species with Danish records (34 %) ended more than 30 days off; species without enough Danish records cannot be corrected, and a similar share of them may be off. Starts are more than 21 days off the 10th percentile in 14 of the 74 species (12 too early); ends are more than 21 days after the 90th percentile in 21, mostly species that flower thinly into autumn, such as *Lamium album*, *Filipendula ulmaria* and white clover. The beta curve gives these tails little resource. Across the 653 landscapes, the mean start over the 488 species with a window everywhere differs from the national mean by *−*4.1 to +7.9 days, later to the north (*r* = 0.56 with latitude; Fig. 3f), and Bornholm flowers about 8 days later than the national mean.

### 6.4 Amounts

Season totals per m^2^ were compared with published field values (Table 8). Without the scaling factors of the previous module, and with the compositions of Section 4.1, most Danish curves fall within the published ranges. Gardens (2.75 g m*^−^*^2^ sugar) and parks (0.59 g) are the means of the British sites whose medians Tew et al. (2021) report as 1.6 and 0.41 g; the site distributions are skewed by a few shrub-rich sites. Hedges and copse edges agree with the woody elements measured in Belgium (Langlois et al., 2020), whereas the British national estimate for hedgerows (Baude et al., 2016) is about twenty times higher; it counts every hedgerow species at its full flowering density. Riverside strips give three quarters of the British streamside value. Verge pollen (0.6 g m*^−^*^2^) is below the range of Polish verges (Jachuła et al., 2022), because the grasses’ pollen no longer counts; field-boundary pollen (3.2 g m*^−^*^2^) is above it. Pasture is far below the value for intensively managed Belgian grassland. For clover-grass leys no measurement per area exists. The NOVANA curves stay well below the potential sugar of the same habitats in the AgriLand data (Baude et al., 2016), which assume every species at full flowering cover.

**Table 8:**
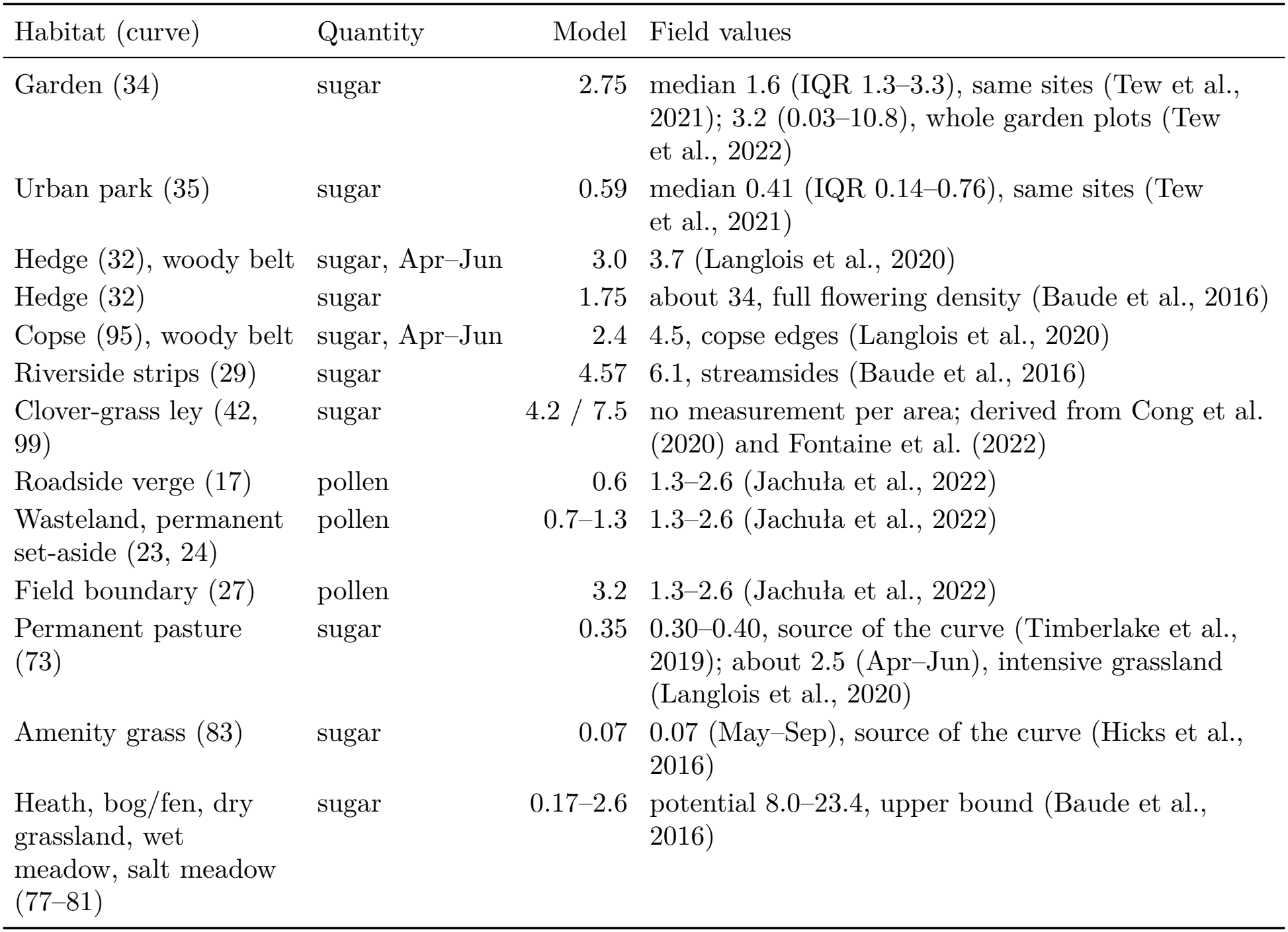
Season totals of the Danish habitat curves against published field values (g m*^−^*^2^ yr*^−^*^1^).

| Habitat (curve) | Quantity | Model | Field values |
|---|---|---|---|
| Garden (34) | sugar | 2.75 | median 1.6 (IQR 1.3–3.3), same sites (Tew et al., 2021); 3.2 (0.03–10.8), whole garden plots (Tew et al., 2022) |
| Urban park (35) | sugar | 0.59 | median 0.41 (IQR 0.14–0.76), same sites (Tew et al., 2021) |
| Hedge (32), woody belt | sugar, Apr–Jun | 3.0 | 3.7 (Langlois et al., 2020) |
| Hedge (32) | sugar | 1.75 | about 34, full flowering density (Baude et al., 2016) |
| Copse (95), woody belt | sugar, Apr–Jun | 2.4 | 4.5, copse edges (Langlois et al., 2020) |
| Riverside strips (29) | sugar | 4.57 | 6.1, streamsides (Baude et al., 2016) |
| Clover-grass ley (42, 99) | sugar | 4.2 / 7.5 | no measurement per area; derived from Cong et al. (2020) and Fontaine et al. (2022) |
| Roadside verge (17) | pollen | 0.6 | 1.3–2.6 (Jachuła et al., 2022) |
| Wasteland, permanent set-aside (23, 24) | pollen | 0.7–1.3 | 1.3–2.6 (Jachuła et al., 2022) |
| Field boundary (27) | pollen | 3.2 | 1.3–2.6 (Jachuła et al., 2022) |
| Permanent pasture (73) | sugar | 0.35 | 0.30–0.40, source of the curve (Timberlake et al., 2019); about 2.5 (Apr–Jun), intensive grassland (Langlois et al., 2020) |
| Amenity grass (83) | sugar | 0.07 | 0.07 (May–Sep), source of the curve (Hicks et al., 2016) |
| Heath, bog/fen, dry grassland, wet meadow, salt meadow (77–81) | sugar | 0.17–2.6 | potential 8.0–23.4, upper bound (Baude et al., 2016) |

## 7 Floral resources in Danish landscapes

### 7.1 Set-up

Denmark is covered by 653 ALMaSS landscapes of 10 *×* 10 km built from national data for 2024 (landscape version 2026.02; Duan et al., in prep.): a field map from the 2024 field parcel register, with fields assigned to farms classified into 17 farm types (eight conventional, eight organic and one other) with crop rotations derived from the 2024 crop areas, and topographic and habitat layers. Because crop flowers depend on farm types, rotations, sowing dates and cuts, they come from ALMaSS runs rather than from a static map. I ran ALMaSS without animals for 30 years (three passes through the ten weather years) on 31 landscapes chosen at random within strata of habitat sugar and its April–June share; the first ten years are a burn-in for the rotations, and results are for years 11–30. Five landscapes chosen to span Danish farming are used as examples (Table 9), with five replicates each; the others had two. Random numbers are keyed to the farm, field and day, so runs with the same seed have the same farm events in every scenario. ALMaSS wrote the daily nectar sugar and pollen of every flowering field and habitat curve, and landscape totals were split into sources: habitat groups by curve and crop groups by crop. The habitat tables of all 653 landscapes give the habitat supply nationally without simulation.

**Table 9:** Example landscapes.

| Landscape | Region and farming | Fields (% of land) | Habitat sugar (mg m<sup>−2</sup> yr<sup>−1</sup>) |
|---|---|---|---|
| DK_ID300 | north Jutland, mixed cattle and arable (running example) | 58 | 553 |
| DK_ID479 | Lolland-Falster, arable with pigs and sugar beet | 75 | 289 |
| DK_ID018 | west Jutland, dairy (conventional and organic) | 51 | 595 |
| DK_ID296 | central Jutland, much semi-natural habitat | 32 | 751 |
| DK_ID648 | Bornholm, late flowering | 64 | 450 |

I report annual sugar and pollen per m^2^ of land by source, daily profiles, the share supplied in April–June, the day by which half of the annual sugar is supplied, and the longest run of days between April and August with less than 20 % of the landscape’s mean April–August sugar supply, a forage-gap measure in the spirit of Horn et al. (2021).

### 7.2 Seasonal pattern and sources

The five example landscapes share one shape (Fig. 4): little supply before mid-April, a large spring peak in mid-May (days 132–144), a sharp drop at the end of May, and a lower, longer summer plateau of sugar from late June to the end of August; in the dairy landscape DK_ID018 the summer sugar of clover-grass leys exceeds the spring peak. Winter rape makes the spring peak: on average over the 31 landscapes it supplies 46 % of the annual pollen and 36 % of the sugar, and up to 61 % of the sugar in rape-rich landscapes. Willow, hazel, alder, fruit trees, forest and gardens supply the little that is available in March and April. The summer sugar comes from clover-grass leys, lime trees in forest, wetland and heath, riverside strips and gardens. Summer pollen is scarce: from June to August the landscapes supply 1.7–3.2 mg m*^−^*^2^ d*^−^*^1^ of pollen, about a tenth of the spring peak (11–40 mg m*^−^*^2^ d*^−^*^1^).

**Figure 4:**
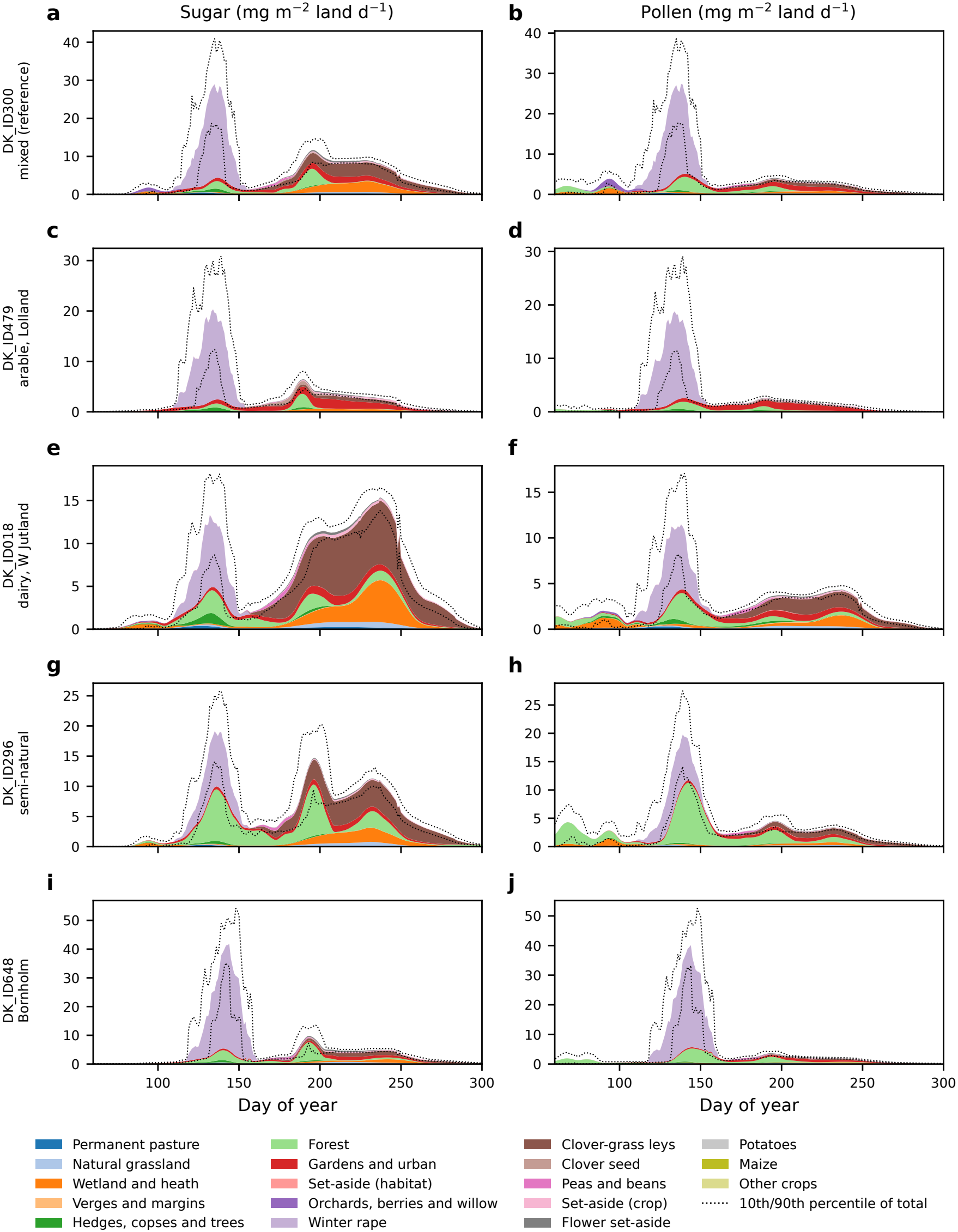
Daily sugar (left) and pollen (right) per m^2^ of land in the five example landscapes (rows; Table 9), stacked by source; mean over years 11–30 and replicates. Dotted lines: 10th and 90th percentiles of the daily total over years and replicates.

Supply is low until spring flowering begins: on the mean curves it first exceeds 20 % of the mean April–August supply on days 92–118 (median 110, about 20 April). After rape flowering it dips again, at the end of May or in early June (days 151–167), to 9–42 % of that mean (median 20 %), but for a shorter time: per landscape and year, the longest run below 20 % after the rape peak is 7 days (median; 90th percentile 16; landscape means 0–19). The longest run between April and August with less than 20 % of the mean supply, 18–32 days (landscape means; mean 24), lies before the rape peak in 97 % of the landscape-years and starts on 1 April in 83 %, so the 1 April limit cuts its start: from March to September the longest run is 52 days on average. Over the 31 landscapes, annual supply is 1.3 g sugar and 0.9 g pollen per m^2^ of land on average; the landscapes were stratified, so this is not a national mean. For bees that fly in spring, most pollen is available in a three-week window.

Fields supply most of the sugar (62 %; 42–79 % between landscapes) and about half of the pollen (56 %; 32–80 %) (Table 10). Averaged over the 31 landscapes, the largest sugar sources are winter rape (36 %), clover-grass leys (21 %), forest (14 %), gardens and urban land (10 %) and wetland and heath (7 %). Natural grassland, permanent pasture, rotational set-aside, hedges, copses and single trees, sown flower set-aside, peas and beans, clover seed and road verges supply 0.4–2.1 % each, because of small areas, cutting, grazing or short flowering, and maize and potatoes supply almost nothing. Forest supplies 22 % of the pollen. Among the habitat species, most sugar comes from lime in July, heather in August, hawthorn in May and two summer plants of wet ground (marsh thistle, wild angelica), followed by *Fuchsia* in gardens, bilberry, sallow and dandelion. Habitat pollen comes from spring trees and shrubs (sycamore, alder, sallow, hazel, hawthorn), with privet, *Fuchsia*, heather and lime in summer.

**Table 10:** Annual sugar / pollen supply by source (g m*^−^*^2^ of land yr*^−^*^1^; mean over years 11–30 and replicates) in the five example landscapes.

| Source | DK_ID300 | DK_ID479 | DK_ID018 | DK_ID296 | DK_ID648 |
|---|---|---|---|---|---|
| Winter rape | 0.50 / 0.46 | 0.38 / 0.35 | 0.18 / 0.17 | 0.19 / 0.18 | 0.73 / 0.68 |
| Clover-grass leys | 0.28 / 0.07 | 0.05 / 0.01 | 0.56 / 0.13 | 0.36 / 0.09 | 0.10 / 0.02 |
| Set-aside fields | 0.02 / 0.01 | 0.03 / 0.01 | 0.02 / 0.01 | 0.02 / 0.01 | 0.02 / 0.01 |
| Flower set-aside | 0.02 / 0.01 | 0.01 / 0.00 | 0.01 / 0.01 | 0.01 / 0.00 | 0.02 / 0.01 |
| Peas and beans | 0.01 / 0.01 | 0.00 / 0.00 | 0.01 / 0.01 | 0.01 / 0.01 | 0.01 / 0.01 |
| Clover seed | 0.01 / 0.00 | 0.02 / 0.01 | 0.00 / 0.00 | 0.00 / 0.00 | 0.01 / 0.00 |
| Natural grassland | 0.03 / 0.01 | 0.00 / 0.00 | 0.05 / 0.02 | 0.04 / 0.02 | 0.04 / 0.02 |
| Permanent pasture | 0.03 / 0.02 | 0.01 / 0.01 | 0.03 / 0.02 | 0.02 / 0.01 | 0.02 / 0.02 |
| Wetland and heath | 0.16 / 0.07 | 0.03 / 0.01 | 0.22 / 0.09 | 0.13 / 0.06 | 0.06 / 0.02 |
| Hedges, copses and trees | 0.02 / 0.02 | 0.02 / 0.02 | 0.03 / 0.02 | 0.01 / 0.01 | 0.02 / 0.02 |
| Forest | 0.12 / 0.14 | 0.05 / 0.06 | 0.15 / 0.13 | 0.44 / 0.42 | 0.20 / 0.21 |
| Gardens and urban | 0.16 / 0.12 | 0.16 / 0.12 | 0.10 / 0.07 | 0.09 / 0.07 | 0.11 / 0.08 |
| Other sources | 0.02 / 0.04 | 0.00 / 0.00 | 0.00 / 0.01 | 0.00 / 0.00 | 0.00 / 0.01 |
| Crops, total | 0.840 / 0.560 | 0.490 / 0.391 | 0.790 / 0.327 | 0.590 / 0.282 | 0.899 / 0.737 |
| All sources | 1.386 / 0.983 | 0.774 / 0.616 | 1.376 / 0.694 | 1.331 / 0.875 | 1.346 / 1.103 |

### 7.3 Open flowers

Counted as open floral units (Eq. 5), the sources rank differently from their sugar. The ranking depends on the unit: clover florets are counted singly (Section 2), and the ley density is sugar converted to FRC florets (Section 5). In the five example landscapes, 27–63 floral units are open per m^2^ of land on average over the year, 31–56 % of them in fields. Most are clover-grass leys (2.3–26.7 per m^2^ of land) and gardens (8.2–14.8), followed by flower set-aside, forest and wetland and heath. Counted as heads of 60–70 florets (Boelt, 2015), leys would give only 0.04–0.4 heads per m^2^ of land, below gardens and winter rape. Winter rape, the largest sugar source, adds only 0.7–2.7 open flowers per m^2^ over the year (up to 50 per m^2^ of land in mid-May, in DK_ID648): its flowers are few per m^2^ of field but rich (1.05 mg sugar each) and open for 1.5 days. With florets counted singly, open flowers peak in July and August (days 193–237) rather than in May, and 22–43 % of the year’s open flowers fall in April–June. The number of flowers a landscape shows and the sugar it offers can thus point to different sources and seasons.

### 7.4 Land use and weather

Annual sugar ranges from 0.77 g per m^2^ of land in the arable DK_ID479 to 1.48 g in DK_ID575, and pollen from 0.62 to 1.23 g. Between-landscape differences explain 80 % of the variance in annual sugar and 81 % in annual pollen; the weather year changes a landscape’s annual sugar by at most 22 % (median ratio of the best to the worst weather year 1.10). The day by which half of the annual sugar is supplied moves by a median of 16 days (up to 27) between weather years within a landscape, but landscapes differ more (standard deviation 23 days between landscapes, 5 within): rape-rich landscapes supply half their sugar by mid-May (day 138 in DK_ID495), dairy landscapes with many clover-grass leys only in late July (day 209 in DK_ID018). Across the 31 landscapes this day correlates with the rape share of sugar (*r* = *−*0.95) and the ley share (*r* = 0.90). These results follow partly from the design. Each species’ season total is fixed (Section 4.3), so weather cannot change habitat amounts in the model; the 31 landscapes were stratified by habitat sugar, which widens the differences between them; and the correlations relate the half-sugar day to shares of the same sugar. With two seasonal peaks, the half-sugar day can also jump between them, so a 16-day range is not necessarily a 16-day shift in flowering. Within these limits, land use sets how much is available and largely when in the model, and weather shifts the timing by about two weeks.

#### Habitats nationally

For the 420 landscapes with at least 50 km^2^ of land, habitat sugar is 0.19–1.71 g per m^2^ of land per year (median 0.48) and habitat pollen 0.15–0.89 g (median 0.38) (Fig. 5). Most of the difference follows the share of land in habitats (*r* = 0.71), more than latitude (*r* = 0.22). Habitat sugar is weighted to summer: 36 % (16–46 %) comes in April–June, and half of it is supplied by mid-July (median day 194). Habitat pollen is split about evenly, with 51 % in April–June. Without crops, the spring sugar of a typical Danish landscape therefore depends on woody habitats and gardens, and winter rape adds almost three times as much in May (median 0.46 g sugar per m^2^ from rape against 0.17 g from habitats in April–June).

**Figure 5:**
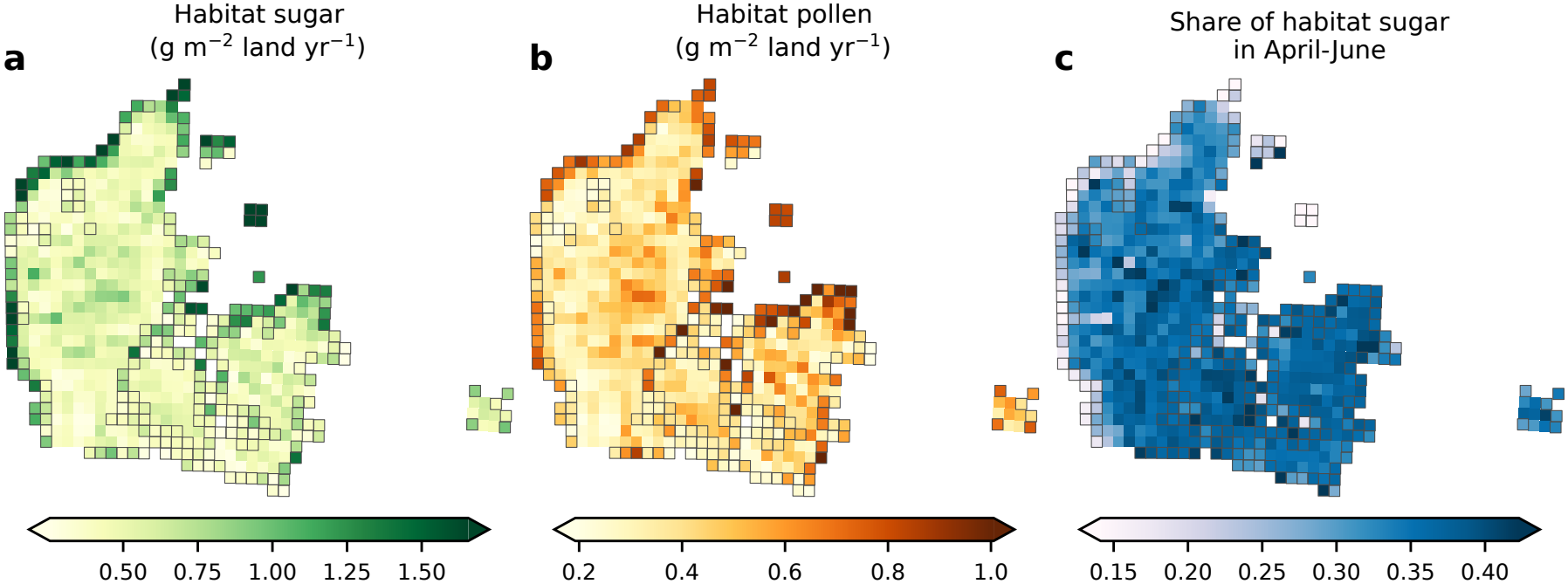
Habitat-only annual sugar (a) and pollen (b) per m^2^ of land, and the April–June share of habitat sugar (c), for the 653 Danish landscapes (10 *×* 10 km squares). Colour scales are clipped at the 2nd and 98th percentiles (arrows), because squares with little land would otherwise set them; outlined squares have less than 50 km^2^ of land.

### 7.5 Which components shape the supply

Three scenarios remove one component each on DK_ID300 (runs without animals, five replicates; Table 11, Fig. 6). In S2 the habitat table is rebuilt with the same compositions, amounts and quality, but each species’ flowering is placed every year by one rule: its mean start and end degree-days (above 5 *^◦^*C from 1 January) over the ten years, so species keep their average timing and only the response to weather is simplified. In S3 every crop flowers in a fixed degree-day window instead of at BBCH 60–69. In S4 flowers return the day after a cut and grazing does not reduce them.

**Table 11:** Floral supply on DK_ID300 under the component scenarios (runs without animals, years 11–30; g m*^−^*^2^ of land). The S1 row equals DK_ID300 in Table 10.

| Scenario | Annual sugar, crops / habitats | April–May sugar | June sugar | April–June pollen |
|---|---|---|---|---|
| S1 full model | 0.840 / 0.546 | 0.62 | 0.08 | 0.69 |
| S2 one degree-day rule for habitat species | 0.839 / 0.545 | 0.62 | 0.08 | 0.69 |
| S3 crops on fixed degree-day windows | 0.839 / 0.546 | **0.15** | **0.55** | 0.68 |
| S4 no cutting or grazing effect | 0.904 / 0.553 | 0.62 | 0.08 | 0.69 |

**Figure 6:**
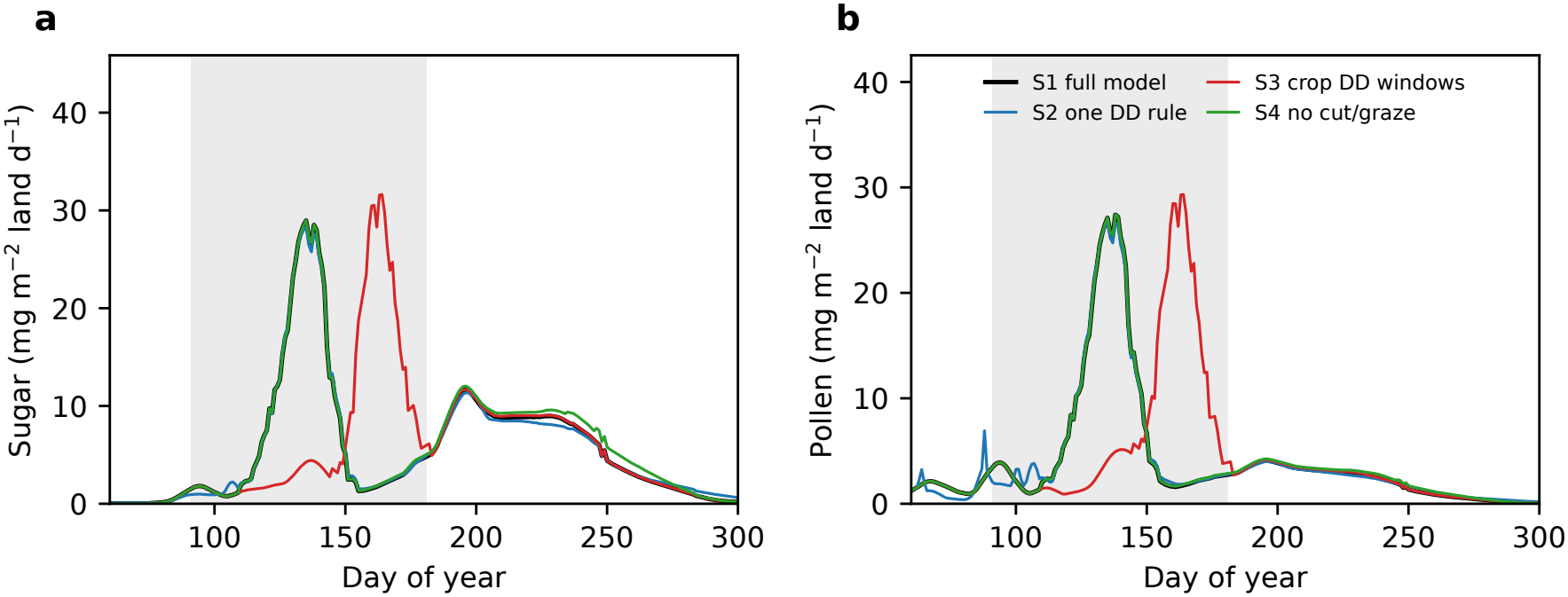
Daily sugar (a) and pollen (b) per m^2^ of land on DK_ID300 under the component scenarios S1–S4 (runs without animals, years 11–30). Shaded: April–June. DD, degree-day.

With fixed crop windows (S3), winter rape flowers in mid-June instead of mid-May (peak day 164 against 135), a month later than its observed flowering in Denmark. April–May sugar falls by three quarters, and the pollen peak moves out of spring. One degree-day rule for all habitat species (S2) hardly changes the landscape average: the species keep their mean timing, and the year-to-year shifts of single species average out over the hundreds of species of a landscape. Within April the supply is redistributed: under S2 it is lower in early April (days 86–96: 0.9 against 1.4 mg m*^−^*^2^ d*^−^*^1^ sugar) and higher in mid-April (days 101–110: 1.6 against 1.0 mg m*^−^*^2^ d*^−^*^1^), while the April totals are almost the same. Without cutting and grazing effects (S4), crop sugar rises by 8 % and habitat sugar by 1 %: clover-grass leys are already counted under cutting, so only the grazing factor is removed, and the cut set-aside fields supply little.

## 8 Discussion

### 8.1 What the model adds

The model gives pollinator models what the introduction asked for: floral resources by habitat and field, by day and between years, that respond to weather and to farm management. Three of its properties are new for landscape-scale models. Flowering is predicted per species from weather by models chosen per species, and every end model is tested on the target climate so that flowering always ends. Crops flower by development stage and are changed by the farm events of the simulation, so that a change in rotation, sowing date or cutting regime changes the flowers. And every composition, amount and borrowed value is recorded in the model files, so that each number can be traced to its source.

The Danish supply is low until late April, has one large peak, winter rape in mid-May, dips briefly in early June and then stays at a longer, lower summer plateau from clover-grass leys, lime, heath and wetland, and gardens. Spring pulses from mass-flowering crops and periods of low supply have been described for arable landscapes elsewhere (Timberlake et al., 2019; Horn et al., 2021); in the model, the longest low period is before rape flowering, and the dip after it is short. Here the timing emerges from farm decisions and weather in each landscape rather than from a fixed calendar. Because each species’ season total is fixed, the model attributes differences in amount to land use; weather can only shift timing, by about two weeks between years. A fixed calendar misses the shift between years, and a single landscape misses the range of amounts and of timing. Static or monthly maps (Ausseil et al., 2018; McCarthy et al., 2025) capture the first; per-landscape daily tables driven by local weather capture both. Counting open floral units instead of sugar changes the picture, but the result depends on the unit: with clover florets counted singly, leys and gardens lead and the peak moves to summer; with clover heads counted as one unit, gardens lead and leys fall below winter rape. A study that counts flowers and one that measures sugar can therefore reach different conclusions about the same landscape.

### 8.2 Phenology models in a simulation

End of flowering is the weak point: every model family has a median *R*^2^ below zero, and end records are scarce. The realistic aim is therefore an unbiased model that always terminates, with large errors corrected where local records exist; Danish iNaturalist records corrected the end of flowering of 25 species whose modelled end was more than a month off. Accuracy scores do not detect non-termination, so a deployment check on the target climate is needed before phenology models are used in simulation. Pure thermal time also overstates how much warming shortens flowering, by about 1.5 times per species (3.0 against 1.8 days per *^◦^*C), which matters for climate-change scenarios; the thermal floor removes non-termination and limits this bias.

### 8.3 Reuse

The phenology models and the habitat table format are independent of ALMaSS and could feed BEEHAVE, Bumble-BEEHAVE or BEE-STEWARD, SolBeePop or Poll4pop (Becher et al., 2014, 2018; Twiston-Davies et al., 2021; Schmolke et al., 2023; Häussler et al., 2017). For another country, the generator needs a composition file and weather; observations improve the phenology models but are not required. The phenology models apply within the climate range of the observations, mainly western and central Europe.

### 8.4 Consequences for calibrated pollinator models

Resources are about an order of magnitude higher than in the previous module, and spring supply is higher still, so pollinator models calibrated on the old inputs need to be re-checked. For the ALMaSS *Osmia bicornis* model (Ziółkowska et al., 2023), such a re-check against field patterns with the new resources and Danish weather is reported separately.

### 8.5 Limitations

Season totals are fixed per species, so years differ in timing only; drought and heat effects on nectar secretion are not modelled. Weeds within fields are not included. Maize pollen has no sourced value and is probably far too low (field maize sheds 3–4 million pollen grains per plant at 9–12.5 plants m*^−^*^2^; Uribelarrea et al., 2002), and the pollen quality of rape, maize and pea is a placeholder. The permanent-pasture densities rest on one UK survey, and intensively managed grassland can hold up to seven times more (Langlois et al., 2020). Gardens and parks follow counts in four British cities, and some of their ornamentals are less common or frost-tender in Denmark (they supply about a third of garden sugar). Lime cover in forest is not recorded separately in the forest statistics and is the largest single uncertainty of habitat sugar. Riverside strips are built from species frequencies, not cover. Of the phenology models, 78 start and 102 end models are unvalidated defaults. The habitat quality score is a mean over species. Pollen of wind-pollinated taxa is excluded, except willow, alder and hazel. The NOVANA plots lie mostly in Natura 2000 sites and may represent better-condition nature than the average protected habitat. Monocarpic biennials flower with one third of their cover, a single factor taken from demographic studies rather than measured in Danish meadows. Sown flower set-aside uses a UK flower-strip curve until Danish sown-mix data exist. Flower longevity, which converts flowers into open flowers, has a species value for three quarters of the floral units and a genus, family or overall median for the rest.

## 9 Conclusions

The ALMaSS flower resource model gives daily nectar, sugar, pollen, pollen quality and open flowers for every habitat and crop, from per-species phenology models, habitat compositions and per-flower amounts, and crop development and management. Start and end of flowering were cross-validated on large observation sets and compared with Danish records, which also corrected the windows of 25 species; habitat amounts were compared with published field values where independent ones exist; crop timing was fitted to crop phenology data but not tested on independent data, and pollen quality and open flowers are not yet evaluated. The end-of-flowering models are tested on the target climate so that flowering ends. Applied to Danish landscapes, the model shows a supply that is low until late April and dominated by a short winter-rape pulse in May; because season totals are fixed per species, the model attributes differences in amount to land use, and weather shifts the timing by about two weeks between years. The model, its inputs for all Danish landscapes and the habitat tables are released with this preprint and can be used by other pollinator models.

## Code and data availability

### Flower resource model

ALMaSS_Flower v1.0.0, https://github.com/TheALMaSS/ALMaSS_Flower, archived on Zenodo, https://doi.org/10.5281/zenodo.25504334 (Duan, 2026). Python *≥* 3.10 with NumPy, pandas, SciPy, scikit-learn 1.8.0 (the version the fitted models were saved with) and PyTorch for the LSTM models; runs on a desktop computer. Contents: the table generator and checks, the phenology fitting pipeline and the 225 fitted models with their registry, the input files (habitat compositions, production and quality, flower longevity, window rules, crop curves and mapping), the scripts that build these inputs from their sources, and the scripts, run settings and result summaries behind this paper. Appendix B lists the data files; there is no separate supplement. Licences: the code is under BSD 3-Clause; all data files and fitted models are under CC BY 4.0 (Appendix B), except the crop flower curves, which are under CC BY-SA 4.0 because their flowering thresholds are fitted to the C2D2 data, published under that licence (Hughes et al., 2023). The CC BY 4.0 files include the files derived from the FRC data (Ziółkowska et al., 2026) and the pollen preference scores (the final score per bee for the 265 scored taxa), with the permission of E. Ziółkowska and N. Capela; the flower longevity file is derived from a CC BY 4.0 database (Filipiak et al., 2022). The FRC input data were taken from a copy of 3 September 2026, which matches the archived FRC Tool v1.0.1 (Ziółkowska, 2026) except that *Sambucus nigra* has no nectar value in the copy and *Achillea millefolium* keeps an earlier floral unit with the same amounts per area. Third-party source data are not included; the repository lists each source, where to obtain it and its terms.

### ALMaSS

C++, https://github.com/TheALMaSS/ALMaSS_pub; the Danish inputs (crop plans, rotations, growth and crop flower curves) are in the ALMaSS working directory, https://github.com/TheALMaSS/ALMaSS_working_dir.

### Data

The weather files and habitat tables of the 653 Danish landscapes are archived with the landscape models, https://doi.org/10.5281/zenodo.24845879 (Duan et al., 2026), all under CC BY 4.0. Summaries of the outputs of the Danish runs, from which the numbers, tables and figures of this paper are made, are in the repository (`papers/preprint/results/`) and its Zenodo archive. ERA5-Land is available from the Copernicus Climate Data Store.

## Use of AI tools

During this work I used Claude (Anthropic), through Claude Code, as an assistant for programming, debugging and writing. The model design, the choice of data and methods, and the interpretation are my own. I reviewed and edited all content produced with this assistance and take full responsibility for the manuscript, the code and the data.

## Acknowledgements

I thank Christopher John Topping for the first conceptual model and the first implementation of pollen and nectar resources in ALMaSS; Elżbieta Ziółkowska and the Floral Resource Calculator team (Better-B, Jagiellonian University) for the FRC data and degree-day phenology models; Nuno Capela for the pollen preference scores; and Elena Fini for the first elastic net and LSTM flowering phenology models, whose model types are refitted here. This work was supported by the Better-B (grant agreement 101081444) and PollinERA (grant agreement 101135005) projects, funded by the European Union’s Horizon Europe programme. I acknowledge the EuroHPC Joint Undertaking for awarding the project EHPC-DEV-2025D10-042 access to MareNostrum 5, hosted by the Barcelona Supercomputing Center (BSC-CNS) in Spain. LUMI access was supported by DeiC National HPC (DeiC-AU-N5-2025110) and the Aarhus University HPC forum. GenomeDK access was supported by DeiC National HPC (DeiC-AU-N2-2025138). UCloud access was supported by the Aarhus University HPC forum.

## A ALMaSS settings

**Table 12:** Flower resource settings in ALMaSS. “Default” is the value in the code; “Paper runs” the value used here.

| Setting | Default | Paper runs | Meaning |
|---|---|---|---|
| ELE_POLLENNECTAR_ON | false | true | switches floral resources on |
| MAP_FLOWER_RESOURCE_FILE | – | per landscape | daily habitat table of the landscape |
| MAP_CROP_FLOWER_CURVES_FILE, MAP_CROP_FLOWER_MAPPING_FILE | – | Danish files | crop curves; crop type to curve |
| FLOWER_PARKLAND_ON | false | true | built-up land with parkland, amenity grass and urban green land serve their habitat curve |
| CROP_FLOWER_BBCH_TIMING_ON | true | true | crop flowering by BBCH 60–69; off: fixed degree-day window (scenario S3, Table 11) |
| FLOWER_LONGEVITY_DEFAULT | 3.0 | 3.0 | flower longevity (days) of a crop curve without its own value |
| FLOWERING_PERIOD_PHASES_LENGTH_ARRAY | 0.275, 0.45, 0.275 | default | share of a crop's window in each phase |
| FLOWERING_PERIOD_PHASES_PROPORTION_ARRAY | 0.15, 0.70, 0.15 | default | share of the season total in each phase |
| FLOWER_CUT_DD_RECOVERY_ON | true | true | regrowth after a cut in degree-days, and the grazing factor |
| FLOWER_CUT_REFLOWER_DD, FLOWER_CUT_RAMP_DD | 500, 200 | 500, 200 | degree-days without flowers after a cut; degree-days to return to the uncut curve |
| FLOWER_GRAZING_FACTOR | 0.8 | 0.8 | multiplier on flowers while animals graze |
| FLOWER_MGMT_EXEMPT_CURVE | 73 | 73 | curve not reduced by cutting or grazing (permanent pasture) |
| FLOWER_CUT_EXEMPT_CURVES | 42 | 42 99 | curves not reduced by cutting (clover-grass leys); grazing still applies |
| FLOWER_POLYGON_PROBE_ON | false | true (open-flower runs) | daily per-polygon output incl. open flowers |
| G_RNG_MODE, G_RNG_ROTATE | 1, true | 1, false | keyed random numbers: draws tied to farm, field and day |

## B Data files of the model

The files below are in the ALMaSS_Flower repository and its Zenodo archive (Code and data availability) and replace a supplement. All are plain text: comma-separated with a header row unless stated, with the column definitions in comment lines at the top of each file or in docs/data.md. Species ids are those of the Floral Resource Calculator throughout. Together with an ALMaSS weather file, these files are all the generator needs to build a habitat table (Section 4).

**Table 13:** Data files of the ALMaSS flower resource model in the repository.

| File | Contents | Size | Licence |
|---|---|---|---|
| phenology/models/phenology_registry.csv and 225 .joblib files | Start and end model chosen for each species, with the parameters of the thermal, thermal-floor and bounded models, the end cap and the file of the fitted model (Section 3, Table 4) | 225 species | CC BY 4.0 |
| data/phenology/window_rules.csv | Danish corrections of the flowering window: fixed or offset start, fixed duration, end shift, minimum length | 108 species | CC BY 4.0 |
| data/habitats/habitat_stacks_DK.csv | Species composition of the 99 Danish habitat curves: for each curve its species with floral units per m<sup>2</sup> and the derived pollen, nectar and sugar per m<sup>2</sup> (tab-separated blocks, no header; Table 5) | 99 curves, 2 752 rows | CC BY 4.0 |
| data/production/species_production.csv | Nectar, sugar and pollen per floral unit and the pollen quality scores per species (Section 4) | 665 species | CC BY 4.0 |
| data/longevity/flower_longevity.csv | Flower longevity per species and crop, with the level it was taken from (species, genus, family or overall median) | 503 taxa | CC BY 4.0 |
| data/crops/DK_crop_pn_curves.csv | The 10 Danish crop flower curves: amounts per flower, quality scores, flowers per m<sup>2</sup>, degree-day or BBCH timing and longevity, with the source of each value in the comment lines (tab-separated; Section 5, Tables 6, 7) | 10 curves | CC BY-SA 4.0 |
| data/crops/DK_crop_pn_mapping.csv | ALMaSS crop type to flower curve, and whether timing counts from 1 January or from sowing (tab-separated) | 46 crop types | CC BY 4.0 |

